# Deep Learning-Driven Multi-Omics Integration for Survival and Drug Response Prediction in Ovarian Cancer

**DOI:** 10.64898/2026.12.10.772832

**Authors:** Sakshi Nawani, Sanjana Sharma, Niyati Bisht, Shailesh Kumar

## Abstract

The complex and heterogeneous molecular landscape of ovarian cancer (OC) continues to limit precise prognosis and personalized treatment selection for patients. Here, we propose an integrative multi-omics framework for survival prediction and drug response modeling for OC. Cox proportional hazards (CoxPH) analysis and Neighborhood component analysis (NCA) were applied to multi-omics and clinical datasets retrieved from The Cancer Genome Atlas (TCGA), Genomics of Drug Sensitivity in Cancer (GDSC), Gene Expression Omnibus (GEO), and Cell Model Passports. The survival prediction module achieved 90.3% accuracy using 113 multi-omics and clinical features from 256 OC patients. For the drug response prediction module, an overall accuracy of 0.82 and an Area under the curve (AUC) of 0.87 were obtained across 109 compounds evaluated in 29 OC cell lines. Predicted IC50 values indicated a strong correlation with experimental measurements for agents such as MK-1775, Pictilisib, Dasatinib, and Gemcitabine. These results showcase that deep learning–driven multi-omics integration presents a robust, scalable approach for survival stratification and therapeutic prioritization in cancer.

## 1. Introduction

In India, ovarian cancer is one of the leading cancers among women, following cervical and breast cancers [1]. Although it has a low prevalence, it is estimated to be roughly three times more lethal [2]. High mortality in ovarian cancer is often associated with its asymptomatic nature, slow progression, and the late onset of clinical symptoms [1],[3],[4],[5]. These challenges highlight the need for a robust, knowledge-based prognostic framework that could assist physicians in tailoring treatments to individual patients and improving patient stratification [6], [7]. Over the past decade, the rapid development of high-throughput profiling technologies has broadened our understanding of the complex molecular landscape of cancer, paving the way for integrative analyses across multiple datasets. Major initiatives such as The Cancer Genome Atlas, International Cancer Genome Consortium, Genomics of Drug Sensitivity in Cancer, and Gene Expression Omnibus have produced datasets, ranging from gene expression, copy number variation (CNV), protein expression, somatic mutation, and anti-cancer drug response data [8], [9], [10], [11]. Extensive multi-omics resources highlight the need for integrative frameworks linking molecular changes to patient prognosis and cancer phenotypes. Such frameworks allow the flow of information between omics layers to be traced, helping to clarify how genetic variation contributes to observable traits [12]. By combining diverse data types, integrative approaches provide deeper biological insights. In contrast, linear models, which capture only direct relationships, often fail to handle the high dimensionality and heterogeneity of multi-omics datasets.

In this study, we present a deep learning framework that merges multiple omics layers to predict patient risk groups and responses across a panel of 109 drugs. Survival and drug-response modelling were developed using CoxPH [13], [14] and NCA [15], respectively, for ovarian cancer. This integrative framework will help select better therapies and advance cancer management strategies.

## 2. Methods and materials

### 2.1 Datasets retrieval

The Cancer Genome Atlas Program (https://www.cancer.gov/ccg/research/genome-sequencing/tcga) and the Genomics of Drug Sensitivity in Cancer database (https://www.cancerrxgene.org/) [15], [16] were used as primary data sources. TCGA was used to retrieve patient-derived multi-omics datasets [15],[17]. This multi-omics dataset for the survival prediction model belonged to the Project: TCGA-OV with Project Name: Ovarian Serous Cystadenocarcinoma from TCGA. Multi-omics and drug response datasets for OV cell lines were retrieved from the GDSC database, which provides broad coverage of tested compounds and extensive drug screening data, including IC50 values, mutation profiles, and gene expression data. Additional omics data were sourced from the Gene Expression Omnibus (https://www.ncbi.nlm.nih.gov/gds/) [17]□, which provided methylation profiles, and Cell Model Passports (https://cellmodelpassports.sanger.ac.uk/) [18]□, which contributed copy number variation data. The additional GEO datasets for IC50 values for drugs on various ovarian cancer cell lines were extracted from GSE68379, GSM1669880, and GSM1670324. An overlapping set of 29 OV cell lines with at least 80% drug-response data was selected.

### 2.2 Dataset preprocessing

#### 2.2.1 TCGA ovarian cancer cohort data

Multi-omics and clinical data for OC patients were fetched from the TCGA-OV cohort. The retrieved data included six data types: CNV (1102 samples), somatic mutations (435 samples), DNA methylation (734 samples), miRNA expression (580 samples), mRNA expression (426 samples), and protein expression (555 samples). Most of the pre-processed datasets were accessed via the FireBrowse utility (http://firebrowse.org). To address missing data entries, raw files were downloaded from the Genomic Data Commons (GDC) Data Portal (https://portal.gdc.cancer.gov/) and processed into the appropriate format. RNA expression data were analyzed in z-scaled RNA-seq format using the expectation-maximization (RSEM) method, and miRNA expression was retrieved as log2-RPM values. Methylation and protein expression datasets, already normalized, were represented as β-values and log2-transformed expression, respectively. CNV values were obtained using Genomic Identification of Significant Targets in Cancer (GISTIC2.0) calls [19], and somatic mutation data were encoded in a binary matrix.

Features with more than 20% missing values were excluded to ensure data quality. The remaining incomplete entries were handled using the “imputeR” package in R [15],[20]□. A total of 256 patients with complete multi-omics and clinical profiles were retained after filtering and aligning the data across all omics layers. To address class imbalance in clinical outcomes (vital status: 144 alive vs. 112 deceased), the Synthetic Minority Oversampling Technique (SMOTE) [21] was applied, increasing the sample size from 256 to 288 [22]. The input datasets for the survival prediction model are available in Supplementary sheet S1.

#### 2.2.2 GDSC, GEO, and Cell Model passports OV cell lines data

Datasets from GDSC, GEO, and Cell Model Passports were filtered to retain only OV cell lines. Gene mutations were encoded in binary format (0 for wild-type and 1 for mutated), β-values were obtained for methylation from processed raw IDAT files, RNA expression data were robust multi-array average (RMA) normalized, and CNV values were discretized to −1 (loss), 0 (neutral), and +1 (gain) for better interpretability. An overlapping set of 29 OV cell lines was selected, each with at least 80% of drug response data and complete data across four omics types. Cell lines and features with more than 20% missing values were discarded to ensure data quality. The remaining values were imputed using the k-nearest neighbors (k-NN) method via the “imputeR” [15] in R. Further filtering was applied to retain genes that were present in the TCGA-OV gene list to ensure biological relevance [15]. The input datasets for the drug-response prediction model are available in the Supplementary sheet S2.

### 2.3 Feature Selection

#### 2.3.1 Cox Proportional Hazards-based feature selection for survival prediction model

The Cox proportional hazards model, a supervised feature selection method, was adopted as the statistical framework for survival analysis [23], [24]. The model allows the quantification of the effect of each covariate (e.g., gene, protein, mutation) on patient survival time. The model imposes no assumptions on the baseline hazard function. The hazard function for an individual at time *t*, given a set of covariates *X =* {*X*_1_, *X*_2_…, *X*_p_}, is modeled as follows.

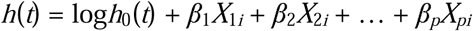

Here, *h*_0_(*t*) represents the baseline hazard, while β_1_,…,β*_p_* are the regression coefficients. The regression coefficients indicate the strength and direction of association between each covariate and the survival risk. Features exhibiting higher absolute coefficient values and statistically significant *p*-values show a stronger association with survival [23], [24].

Given an omics dataset structured as an *n* × *p* matrix, where *n* is the number of patients and *p* is the number of features (e.g., genes or methylation sites), univariate CoxPH models were independently fitted for each feature. Survival time and vital status were used as outcome variables. This procedure was carried out across all six omics modalities: mRNA, miRNA, DNA methylation, CNV, somatic mutations, and protein expression. Clinically informative features were identified by applying *p*-value thresholds to the Wald statistics derived from each univariate model. For the mRNA, miRNA, methylation, and RPPA datasets, features with *p* < 0.05 were retained. A more relaxed threshold of *p* < 0.1 was used for CNV and mutation datasets due to their inherent sparsity. From the significant features, the top 20 features per omics type, ranked by lowest *p*-values, were selected as input for the survival prediction model. The supervised filtering strategy effectively reduced dimensionality by restricting the feature space to variables with relevant survival associations. This filtering enhanced both the interpretability and robustness of subsequent predictive models. The selected features (i.e., CoxPH output) for miRNA, mRNA, Protein, and Methylation datasets are 256 X 20, and for CNV and Mutation datasets are 256 X 15 and 256 X 18, respectively.

#### 2.3.2 NCA-based feature selection for drug response prediction model

High-dimensional omics data make it difficult to build reliable clinical prediction models, so effective feature engineering is needed to identify a lower-dimensional structure. Since many biological processes are correlated, they can often be represented in reduced subspaces. Traditional variance- and correlation-based approaches, such as principal component analysis (PCA), correspondence analysis, partial triadic analysis, and multiple co-inertia analysis, have been useful but do not account for class label information. To overcome this limitation, NCA was applied as a supervised dimensionality reduction method. NCA used a Mahalanobis distance metric for k-nearest neighbors classification and reduced dimensionality by constraining this metric to a low rank, allowing the selection of informative features from high-dimensional data [15].

Drug sensitivity was represented by IC50 values assigned to each cell line. Omics datasets were pre-processed by removing entirely missing columns, converting all features to a numeric format, imputing missing values, and filtering out low-variance features. Continuous IC50 values were then binarized to define drug response classes. For each drug, K-means clustering (k=2) was performed across cell lines, and the mean of the two cluster centroids was used as a threshold. Values below the threshold were labeled as sensitive, while those at or above the threshold were assigned as resistant [15], yielding a binary response matrix for supervised NCA. Following feature selection, data from the four omics layers were combined through late integration. The total feature counts (i.e., NCA output) per dataset used in multi-omics integration for constructing the drug response model for CNV, mRNA, Methylation, and Mutation are 17 X 29, 12 X 29, 10 X 29, and 14 X 29, respectively. The selected features were concatenated into a single representation that preserved complementary biological signals.

### 2.4 Multi-omics feature integration

In the survival prediction model, a unified single multi-omics representation was constructed using an early integration approach. Early integration was achieved by concatenating selected features from six omics layers into a single input space for the networks [25]. After normalization and CoxPH-based selection, the top 20 features from each omics type were combined. The six individual omics datasets, each represented as an *m × n* matrix (where m is the number of samples and n is the number of selected features), were combined to produce a single *m × 6n* integrated feature matrix. Consequently, this yielded a comprehensive feature matrix of size 288 × 113. This integrated matrix was used as input to the deep learning model, which learned joint representations across molecular layers and identified cross-modality interactions associated with patient survival.

In drug response prediction, for OV cell lines, a late-integration strategy [15] was used to merge the selected features from each omics layer. Late integration was applied to retain the distinct characteristics of each omics layer before integrating their selected features for the final model training. Following feature selection using Neighbourhood component analysis, the resulting matrices from each omics type were concatenated horizontally to form a unified multi-omics feature matrix [15]. For instance, if each omics layer contributed a matrix of shape *m × n*, the integrated matrix had a final shape of *m × 4n*, preserving the unique characteristics of each dataset.

### 2.5 Prediction model

#### 2.5.1 Survival prediction model

The deep neural network (DNN) model was developed for binary survival classification (alive vs deceased) of cancer patients using multi-omics features [15], [26]. An early integration strategy yielded a unified feature vector of size *m × 113*, serving as the network input. The model architecture featured two fully connected hidden layers with 7 neurons each, followed by a sigmoid-activated output node. Rectified linear unit (ReLU) activation was applied to the hidden layers. To prevent overfitting, model complexity was constrained using L2 regularization, and input features were standardized using Z-score normalization. Binary cross-entropy loss was used as the training loss [27], suitable for probabilistic binary classification tasks as formulated below.

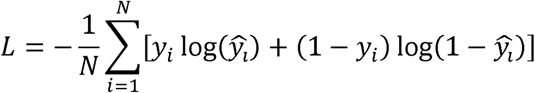

Where *y*_i_ ∈ {0,1} denotes the true survival label, and ŷ_i_ ∈ (0,1) is the predicted probability of survival for the *i*^th^ patient.

Model parameters were optimized using the Adam optimizer with a learning rate of 0.001, and hyperparameter tuning was done by Bayesian optimization. The network was implemented using Keras (TensorFlow backend) (https://keras.io) and integrated within a Scikit-learn (https://scikit-learn.org) pipeline for cross-validation and optimization.

#### 2.5.2 Drug response prediction model

A deep learning-based drug response prediction model was developed in Python IDLE 3.10.0, using TensorFlow’s Keras API [23]. This model was built and trained exclusively in Python. It utilized multi-omics data (RNA, mutations, methylation, CNVs) from OV cell lines to predict binary drug responses (sensitive or resistant) for 109 selected drugs. The drugs were chosen based on initial accuracy metrics, excluding those with accuracy below 0.5. The model was designed as a feedforward neural network, following recent approaches to drug-sensitivity modeling [28]. It included multiple fully connected layers with batch normalization and leaky ReLU activations to enhance stability and learning, while dropout layers were employed to mitigate overfitting. The final output layer applied a sigmoid activation function for binary classification of drug sensitivity. Omics features were combined for each drug, with missing values filled with zeros. Each drug was trained separately using its binary IC50 response values, while Optuna (https://github.com/optuna/optuna) [25] was used for hyperparameter optimization. To address class imbalance, cost-sensitive learning was applied through class-weighted binary cross-entropy with MSE-inspired reweighting, ensuring balanced treatment of sensitive and resistant classes. Although drug response prediction was treated as a classification task, the original IC50 values were binarized into sensitive or resistant classes using K-means clustering [15]□. It attempts to make the inter-cluster points as similar as possible while maintaining the maximum possible separation between clusters, as defined by the objective function in the following equation:

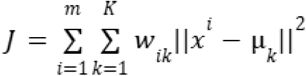

For validation, waterfall analysis [18] was also conducted to assess the distribution of IC50 values. For linear distributions, the median IC50 value was used, and the combined approach enabled accurate thresholding for 109 drugs. The final model, trained with optimized parameters, demonstrated strong generalization across folds and showcased robust drug response classification.

### 2.6 Model hyperparameter optimization

#### 2.6.1 Survival model

Bayesian optimization was used to identify the optimal model configuration for survival classification. BayesSearchCV (https://scikit-optimize.github.io/stable/modules/generated/skopt.BayesSearchCV.html) from the scikit-optimize package (https://scikit-optimize.github.io) was used to search for the hyperparameter space. The search focused on tuning the L2 regularization coefficient λ over the continuous range [10^−3^,1], sampled on a log-uniform scale. A total of 20 iterations were conducted using 10-fold stratified cross-validation to ensure robust model evaluation. The optimal configuration was selected based on validation accuracy.

The best-performing regularization strength was: =0.0318

λ = 0.0318

The final DNN model was retrained using this optimal parameter on the full training set and evaluated via 10-fold cross-validation. Model performance was further assessed using classification metrics, including accuracy, precision, recall, and AUC.

#### 2.6.2 Drug response

Hyperparameter tuning was conducted using Optuna [25], a powerful Bayesian optimization framework. Optuna used a Tree-structured Parzen estimator (TPE) to model the objective function and to propose new hyperparameter sets likely to improve performance. Unlike grid or random search, Bayesian optimization builds a probabilistic model of the objective function and uses it to select the most promising hyperparameters for subsequent trials. During the optimization stage, the hidden layer size, learning rate, and L2 regularization coefficient were systematically tuned. The hidden layer size was chosen from the values 8, 16, and 32, while the learning rate and L2 regularization coefficient were sampled from log-uniform distributions ranging from 10□□ to 10⁻² and 10□□ to 10⁻¹, respectively. The optimization objective minimized a composite score combining prediction accuracy and R², ensuring balanced performance across classification and regression aspects of drug response prediction. Stratified three-fold cross-validation was used to preserve class balance across the folds, and cost-sensitive class weighting was applied within each fold to address class imbalance. After completing twenty optimization trials, the best-performing hyperparameters were identified as a hidden layer size of 8, a learning rate of approximately 0.0088, and an L2 regularization coefficient of approximately 0.0131. These optimized values were then fixed and incorporated into the final training pipeline described in section 2.5. This two-step approach allowed the final models to achieve improved generalization and robust performance while maintaining reproducibility across drug-specific training.

## 3. Results

### 3.1 Feature selection output for survival prediction

CoxPH-based feature selection was applied independently to each omics dataset after preprocessing. The feature selection retained the top 20 features most significantly associated with overall survival (*p-value* < 0.05 for mRNA, miRNA, methylation, and protein, and *p < 0.1* for mutation and CNV). These selected features were utilized as the final multi-omics input to the DL model. The feature selection process reduced the dimensionality of the multi-omics dataset, overcoming the curse of dimensionality. The feature matrix sizes for each omics dataset, before and after feature selection, are mentioned in Supplementary sheet S3.1. Further, biological relevance was ensured by identifying survival-significant genes, proteins, and regulatory elements. The selected features were utilized for biological interpretation. Gene symbols corresponding to the chosen mRNA, mutation, and CNV features were extracted and compiled into gene sets for downstream enrichment analyses. The gene sets revealed pathway-level insights and functional annotation of survival-associated molecular signatures.

### 3.2 Performance of DNN-based survival prediction model for OC patients

The DNN-based survival prediction model data were combined with clinical variables, including OS_Time, age, lymphatic invasion, histological type, clinical stage, gender, and vital status. A total of 113 multi-omics and clinical features were selected to classify OC patients into two survival risk groups, i.e., high-risk and low-risk, based on survival event outcomes. Each of the two hidden layers in the feed-forward neural network had seven neurons, and the ReLU activation function was used. An output layer with two neurons was activated using the softmax function to distinguish between the survival classes. The model was trained with the Adam optimizer with categorical cross-entropy as the loss function and L2 regularization (λ = 0.733018) to minimize overfitting. The model evaluation was performed using a 10-fold stratified cross-validation strategy. The survival prediction model achieved an average accuracy of 90.3%. The receiver operating characteristic (ROC) curve showed strong separation between the classes, with an AUC of approximately 0.95. Other metrics, including precision, recall, F1-score, specificity, Matthews correlation coefficient (MCC), and Cohen’s Kappa, were also evaluated. Table 1 presents the performance metrics to demonstrate the classifier’s discriminative performance. The aggregated confusion matrix (Fig. 1a) and ROC-AUC curve (Fig. 1b) confirmed the model’s ability to accurately separate OC patients into high-risk and low-risk categories without substantial overfitting. Partial external validation was performed using reduced omics combinations to assess the contribution of each omics layer to model performance (Supplementary sheet S3.2). The predictive accuracy decreased when fewer omics layers were used, highlighting the advantage of integrative multi-omics modeling over reduced or single-omics approaches.

**Figure 1:**
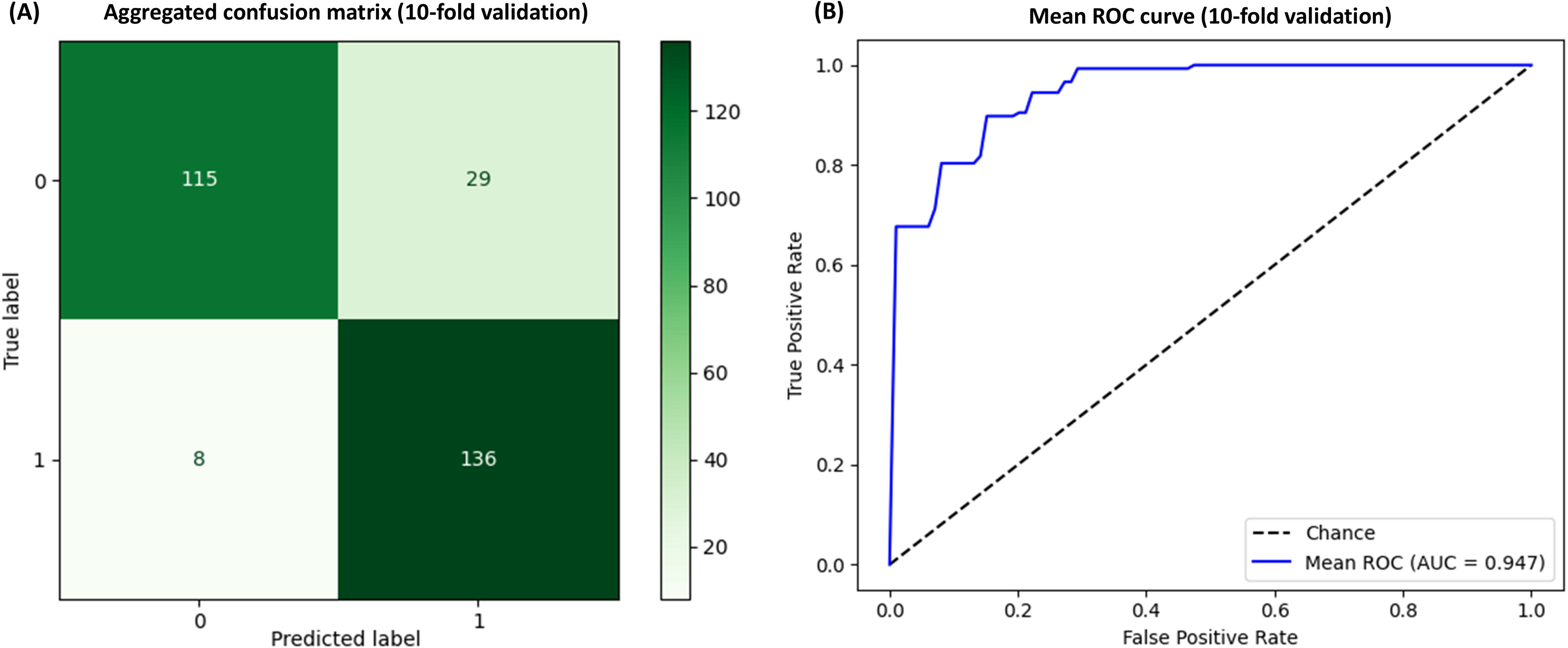
Performance evaluation of the survival prediction model. (A) Aggregated confusion matrix showcasing model predictions across the two survival classes, with most observations correctly classified. (B) ROC curve averaged over the 10-fold cross-validation, indicating excellent predictive capability (AUC = 0.947).

**Table 1:** Performance metrics after 10-fold cross-validation for the survival prediction model.

|  | **Mean** | **Standard deviation** |
|---|---|---|
| **Accuracy** | 0.902955665 | 0.06030376271 |
| **AUROC** | 0.9514285714 | 0.04693954232 |
| **Precision** | 0.8825326797 | 0.07601513133 |
| **Recall** | 0.939047619 | 0.07992816124 |
| **F1-score** | 0.9070053567 | 0.05689227098 |
| **Specificity** | 0.8676190476 | 0.09054021683 |
| **MCC** | 0.8130422102 | 0.119898171 |
| **Kappa** | 0.80591133 | 0.1206075254 |

### 3.3 Drug response prediction model using multi-omics integration for OC patients

A deep learning-based drug response prediction model was developed using multi-omics data (RNA, mutation, methylation, CNV) from 29 ovarian cancer cell lines to predict responses for 109 drugs. IC50 values were binarized into sensitive or resistant classes using k-means clustering, with waterfall analysis providing complementary threshold validation. The feedforward neural network included fully connected layers with batch normalization, Leaky ReLU activations, and dropout layers to improve stability and reduce overfitting. Cost-sensitive learning via class-weighted binary cross-entropy ensured balanced treatment of sensitive and resistant classes. Hyperparameters were optimized using Optuna’s Bayesian framework, yielding a hidden layer size of 8, a learning rate of 0.0088, and L2 regularization of 0.0131. The trained model achieved strong predictive performance, with an overall accuracy of 0.82, an AUC of 0.87, and a mean squared error (MSE) of 0.12 (Fig. 2). Predicted IC50 values showed strong linear correlation with observed values, particularly for top-performing drugs such as MK-1775, Pictilisib, Dasatinib, Gemcitabine, Olaparib, and Rapamycin. MK-1775 and Pictilisib achieved 96% accuracy, with r² values of 0.86 and 0.83, respectively. Dasatinib and Gemcitabine achieved 94% and 89% accuracy, respectively, with r² values of 0.82 and 0.65 (Fig. 3). Analysis of individual drug performance revealed that some drugs consistently achieved high accuracy and strong correlation with experimental IC50 values. For example, MK-1775 and Pictilisib demonstrated both high sensitivity and specificity across cell lines, while Gemcitabine and Dasatinib also performed strongly. The IC50 distributions were drug-specific, emphasizing the need for individualized thresholds. This analysis highlights the model’s ability to identify the most effective drugs for OV cell lines, supporting its use in guiding experimental prioritization.

**Figure 2:**
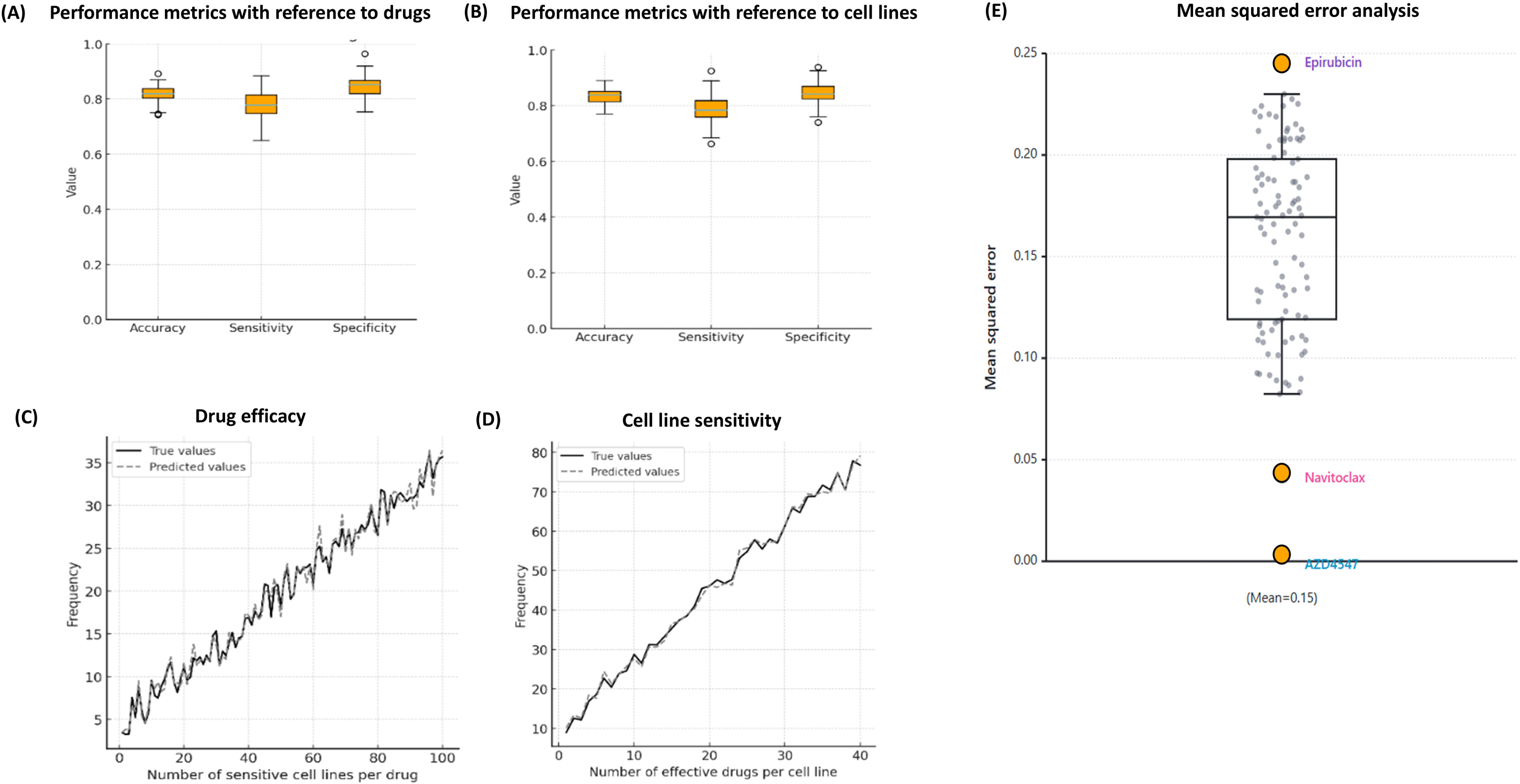
Performance metrics of the drug response model. (A) The box plot shows accuracy, sensitivity, and specificity across all drugs. (B) The box plot shows accuracy, sensitivity, and specificity across all cell lines. (C) The scatter plot depicts the number of effective drugs per drug molecule. (D) The scatter plot depicts the number of effective drugs per cell line. (E) Mean squared error (MSE) across predicted drug response.

**Figure 3:**
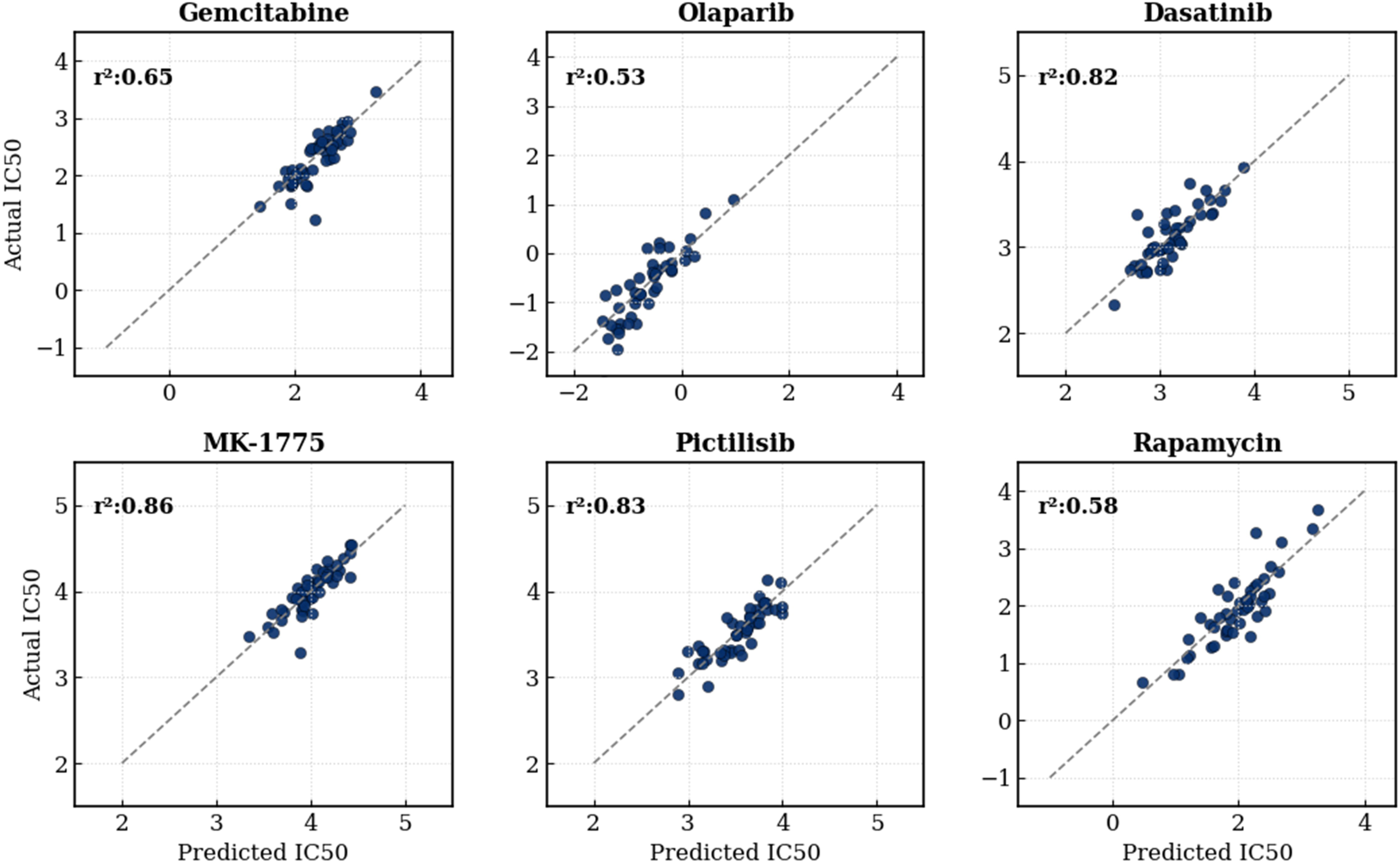
The drug response model, trained using the multi-omics profiles of cell lines, is effectively predicting sensitivities for 109 drugs. The figure illustrates the model’s performance for key cancer therapeutics using the r² metric as an indicator of prediction accuracy. (In an ideal scenario, all data points would align on the diagonal line *y = x* (dashed line) with an r² value of 1).

### 3.4 Comparison of the proposed drug response prediction model with existing methods

The proposed deep learning-based drug response prediction model was evaluated against widely used methods, including SVM-based and MOLI models [15], using the same ovarian cancer cell line dataset. The proposed model demonstrated superior performance, achieving an overall accuracy of 0.82, an AUC of 0.87, and an MSE of 0.12. In contrast, the SVM model achieved an accuracy of 0.69, an AUC of 0.59, and an MSE of 0.28, while MOLI achieved an accuracy of 0.75, an AUC of 0.61, and an MSE of 0.20. These results highlight the significant advantage of integrating multi-omics data with a neural network framework, providing more robust and precise predictions than traditional machine learning or late-integration methods. For comparative analysis, the SVM model was implemented in-house using features selected through NCA. In both instances, the proposed model outperformed these approaches, demonstrating consistent predictive reliability across a broader set of drugs. External validation using independent patient data further confirmed the model’s generalizability, with an overall prediction accuracy of 0.71. This indicates the robustness of the method and its potential application for personalized drug selection in ovarian cancer.

### 3.5 Gene set enrichment analysis (GSEA) for OC patients

In addition to survival prediction, the biological interpretation of the selected multi-omics features associated with OC was derived. The subset of features retained through CoxPH analysis was explored for molecular pathways potentially underlying patient prognosis. The high-ranking genes selected from the mRNA dataset were subjected to GSEA. The analysis was performed using the Reactome knowledgebase. This identified enriched biological pathways and molecular functions associated with survival risk groups. Table 2 shows the top enriched Reactome pathways.

**Table 2:** Top enriched Reactome pathways obtained from GSEA.

| **Pathway name** | **p-value** | **Submitted genes** |
|---|---|---|
| TP53 Regulates Transcription of DNA Repair Genes | 2.94E-14 | POLR2B, ATM, BRCA1, TP53, ATR |
| Transcriptional Regulation by TP53 | 9.30E-13 | POLR2B, PTEN, ATM, CHD4, BRCA1, TP53, ATR |
| Gene expression (Transcription) | 6.79E-09 | POLR2B, CDH1, PTEN, ATM, CHD4, BRCA1, NUP98, ARID1A, TP53, BAP1, ATR, KDM6A |
| Generic Transcription Pathway | 2.51E-07 | POLR2B, CDH1, PTEN, ATM, CHD4, BRCA1, ARID1A, TP53, BAP1, ATR |
| SUMOylation of DNA damage response and repair proteins | 5.72E-07 | STAG2, BRCA1, NUP98, BAP1 |

### 3.6 Cross-omics integration and functional mapping for survival prediction model

Survival-relevant gene sets derived from mRNA, methylation, CNV, and mutation data were integrated and mapped onto KEGG pathways using the DAVID tool. Table 3 lists the top KEGG pathways related to OC. These pathway enrichment results suggest that survival in OC patients is also driven by perturbations in broader regulatory circuits.

**Table 3:** Top KEGG pathways related to ovarian cancer.

| **KEGG Term ID** | **Pathway Name** | **p-value** |
|---|---|---|
| hsa03440 | Homologous recombination | 2.16E-05 |
| hsa02010 | ABC transporters | 3.14E-05 |
| hsa03460 | Fanconi anemia pathway | 6.97E-05 |
| hsa01524 | Platinum drug resistance | 2.34E-04 |
| hsa05200 | Pathways in cancer | 0.019886 |
| hsa05206 | MicroRNAs in cancer | 0.037641 |
| hsa04151 | PI3K-Akt signaling pathway | 0.059262 |

## 4. Discussion

The DL-based multi-omics model supports accurate risk stratification and drug response prediction by modeling complex inter-variable relationships [29], [30] derived from existing data. These findings may guide improved screening strategies and therapeutic decision-making [31], [32], ultimately minimizing exposure to ineffective therapies [33]. Using a combination of CoxPH analysis and GSEA, we derived a *p-value-*based ranking strategy to identify molecular features associated with OC survival within the gene pool (Table 3). TP53-mediated and downstream transcriptional regulation were highly enriched among the top-ranked genes, consistent with the high frequency of TP53 mutations in high-grade cancers [34], [35], [36]. Several critical DNA-damage response genes, such as BRCA1, ATM, and ATR, also showed enrichment, indicating their involvement in the homologous recombination repair pathway [35], [36], [37], [38], [39], [40], [41], [42]. The enrichment of PTEN, ARID1A, BAP1, STAG2, KDM6A, and CHD4 genes indicates broader alterations in chromatin architecture and epigenetic regulation [43], [44], [45], [46], [47], [48], but the presence of NUP98 suggests further impacts on nucleocytoplasmic transport that may affect transcriptional control [49], [50]. The drug response model effectively showcases the non-linear relationship between molecular profiles and drug responses. MK-1775 (r^2^=0.86), Pictilisib (r^2^=0.83), Dasatinib (r^2^=0.82), and Gemcitabine (r^2^=0.65) (Fig. 3) were amongst the top-performing drugs. The model shows a high correlation between predicted and observed IC50 values, indicating its ability to identify compounds likely to produce a strong therapeutic response. The approach is adaptable and can be expanded to include additional omics layers, such as proteomics or metabolomics, to improve predictive accuracy. Despite challenges such as sparse or ambiguous clinical data, the framework offers a solid basis for guiding precision drug selection in ovarian cancer.

## 5. Conclusion

Survival statistics remain central to clinical prognosis, but they only reflect part of a patient’s overall response to treatment. With the increasing availability of large, high-dimensional datasets, it has become possible to examine multiple layers of biological information at once. As these resources expand, the challenge has shifted from generating data to developing analytical approaches that can make sense of it. In this study, we applied a deep learning framework that brings together multi-omics features and clinical variables. The model was able to separate individuals into low- and high-risk groups and detect patterns of drug response across a broad range of compounds. These results suggest that looking at survival and treatment sensitivity together provides a more complete picture of disease behaviour. Overall, our findings show that integrating multiple omics layers within a single predictive model can support more personalized treatment strategies and help refine therapeutic decisions for individual patients.

## Supporting information

Supplementary sheet S1

Supplementary sheet S2

Supplementary sheet S3

## Acknowledgements

All the authors gratefully acknowledge the DBT e-Library Consortium (DeLCON) for providing access to e-material and the Computational Biology & Bioinformatics Facility (CBBF) of NIPGR for their support. SK acknowledges the core research grant of BRIC-NIPGR, New Delhi, for this research work.

## CRediT authorship contribution statement

**Sakshi Nawani:** Data curation, analysis, writing-original draft.

**Sanjana Sharma:** Data curation, analysis, writing-original draft.

**Niyati Bisht:** Data curation, analysis, writing-original draft.

**Shailesh Kumar:** Conceptualization, Methodology, writing-reviewed & edited the manuscript, conceived and coordinated the project, and provided overall supervision.

All authors read and approved the final version of the manuscript.

## Declaration of generative AI and AI-assisted technologies in the writing process

During the preparation of this work, the authors used ChatGPT to improve language and readability. The authors reviewed and edited the content as needed and assumed full responsibility for the publication’s content.

## Ethics Statement

This research does not need an Ethics statement because it’s totally based on analysis of freely available datasets, do not need any permission.

## References

[1] N. M. Gangane, B. U. Patil, and P. V. Ghongade, “Ovarian cancer: A report from population-based cancer registry at central rural India,” J Cancer Res Ther, vol. 19, no. Suppl 2, pp. S857–S862, Jan. 2023, doi: 10.4103/jcrt.jcrt_1426_22.

[2] A. Yoneda, M. E. Lendorf, J. R. Couchman, and H. A. B. Multhaupt, “Breast and Ovarian Cancers,” Journal of Histochemistry & Cytochemistry, vol. 60, no. 1, pp. 9– 21, Jan. 2012, doi: 10.1369/0022155411428469.

[3] P. Kordowitzki et al., “Transforming treatment paradigms: Focus on personalized medicine for high grade serous ovarian cancer,” CA Cancer J Clin, vol. 75, no. 5, pp. 436–460, Oct. 2025, doi: 10.3322/caac.70008.

[4] C. J. Reade, J. J. Riva, J. W. Busse, C. H. Goldsmith, and L. Elit, “Risks and benefits of screening asymptomatic women for ovarian cancer: A systematic review and meta-analysis,” Gynecol Oncol, vol. 130, no. 3, pp. 674–681, Sep. 2013, doi: 10.1016/j.ygyno.2013.06.029.

[5] K. H. Lu, “Screening for Ovarian Cancer in Asymptomatic Women,” JAMA, vol. 319, no. 6, p. 557, Feb. 2018, doi: 10.1001/jama.2017.21894.

[6] A. Kharchenko and A. Balabai, “Revolutionizing Cancer Care: The Role of Artificial Intelligence in Diagnosis, Prognosis, and Personalized Medicine,” The Ukrainian Scientific Medical Youth Journal, vol. 157, no. 3, pp. 72–81, Sep. 2025, doi: 10.32345/USMYJ.3(157).2025.72-81.

[7] M. K. Ahmed et al., “Leveraging Big Data Analytics for Personalized Cancer Treatment: An Overview of Current Approaches and Future Directions,” Journal of Engineering, vol. 2025, no. 1, Jan. 2025, doi: 10.1155/je/9928467.

[8] W. Yang et al., “Genomics of Drug Sensitivity in Cancer (GDSC): a resource for therapeutic biomarker discovery in cancer cells,” Nucleic Acids Res, vol. 41, no. D1, pp. D955–D961, Nov. 2012, doi: 10.1093/nar/gks1111.

[9] E. Clough and T. Barrett, “The Gene Expression Omnibus Database,” 2016, pp. 93–110. doi: 10.1007/978-1-4939-3578-9_5.

[10] J. Zhang et al., “The International Cancer Genome Consortium Data Portal,” Nat Biotechnol, vol. 37, no. 4, pp. 367–369, Apr. 2019, doi: 10.1038/s41587-019-0055-9.

[11] K. Tomczak, P. Czerwińska, and M. Wiznerowicz, “Review The Cancer Genome Atlas (TCGA): an immeasurable source of knowledge,” Współczesna Onkologia, vol. 1A, pp. 68–77, 2015, doi: 10.5114/wo.2014.47136.

[12] I. Subramanian, S. Verma, S. Kumar, A. Jere, and K. Anamika, “Multi-omics Data Integration, Interpretation, and Its Application,” Bioinform Biol Insights, vol. 14, p. 117793221989905, Jan. 2020, doi: 10.1177/1177932219899051.

[13] M. S. K, J. Preetha, K. N. Reddy, S. Ramya, Y. S, and S. Murugan, “Survival Analysis with Cox Proportional Hazards Model in Predicting Patient Outcomes,” in 2024 5th International Conference on Electronics and Sustainable Communication Systems (ICESC), IEEE, Aug. 2024, pp. 1155–1161. doi: 10.1109/ICESC60852.2024.10689732.

[14] S. Germer et al., “Survival analysis for lung cancer patients: A comparison of Cox regression and machine learning models,” Int J Med Inform, vol. 191, p. 105607, Nov. 2024, doi: 10.1016/j.ijmedinf.2024.105607.

[15] V. Malik, Y. Kalakoti, and D. Sundar, “Deep learning assisted multi-omics integration for survival and drug-response prediction in breast cancer,” BMC Genomics, vol. 22, no. 1, p. 214, Dec. 2021, doi: 10.1186/s12864-021-07524-2.

[16] W. Yang et al., “Genomics of Drug Sensitivity in Cancer (GDSC): a resource for therapeutic biomarker discovery in cancer cells,” Nucleic Acids Res, vol. 41, no. D1, pp. D955–D961, Nov. 2012, doi: 10.1093/nar/gks1111.

[17] M. Oh et al., “DRIM: A Web-Based System for Investigating Drug Response at the Molecular Level by Condition-Specific Multi-Omics Data Integration,” Front Genet, vol. 11, Nov. 2020, doi: 10.3389/fgene.2020.564792.

[18] X.-Y. Liu and X.-Y. Mei, “Prediction of drug sensitivity based on multi-omics data using deep learning and similarity network fusion approaches,” Front Bioeng Biotechnol, vol. 11, Apr. 2023, doi: 10.3389/fbioe.2023.1156372.

[19] C. H. Mermel, S. E. Schumacher, B. Hill, M. L. Meyerson, R. Beroukhim, and G. Getz, “GISTIC2.0 facilitates sensitive and confident localization of the targets of focal somatic copy-number alteration in human cancers,” Genome Biol, vol. 12, no. 4, p. R41, Apr. 2011, doi: 10.1186/gb-2011-12-4-r41.

[20] A. R. Owens, C. E. McInerney, K. M. Prise, D. G. McArt, and A. Jurek-Loughrey, “Novel deep learning-based solution for identification of prognostic subgroups in liver cancer (Hepatocellular carcinoma),” BMC Bioinformatics, vol. 22, no. 1, p. 563, Dec. 2021, doi: 10.1186/s12859-021-04454-4.

[21] N. V. Chawla, K. W. Bowyer, L. O. Hall, and W. P. Kegelmeyer, “SMOTE: Synthetic Minority Over-sampling Technique,” Journal of Artificial Intelligence Research, vol. 16, pp. 321–357, Jun. 2002, doi: 10.1613/jair.953.

[22] A. Abadi et al., “Cox models survival analysis based on breast cancer treatments.,” Iran J Cancer Prev, vol. 7, no. 3, pp. 124–9, 2014.

[23] D. V. Dawson, D. R. Blanchette, and B. L. Pihlstrom, “Application of Biostatistics in Dental Public Health,” in *Burt and Eklund’s Dentistry, Dental Practice, and the Community*, Elsevier, 2021, pp. 131–153. doi: 10.1016/B978-0-323-55484-8.00013-7.

[24] Y. Zhang, G. Wong, G. Mann, S. Muller, and J. Y. H. Yang, “SurvBenchmark: comprehensive benchmarking study of survival analysis methods using both omics data and clinical data,” Gigascience, vol. 11, Jul. 2022, doi: 10.1093/gigascience/giac071.

[25] M. Picard, M.-P. Scott-Boyer, A. Bodein, O. Périn, and A. Droit, “Integration strategies of multi-omics data for machine learning analysis,” Comput Struct Biotechnol J, vol. 19, pp. 3735–3746, 2021, doi: 10.1016/j.csbj.2021.06.030.

[26] K. Chaudhary, O. B. Poirion, L. Lu, and L. X. Garmire, “Deep Learning–Based Multi-Omics Integration Robustly Predicts Survival in Liver Cancer,” Clinical Cancer Research, vol. 24, no. 6, pp. 1248–1259, Mar. 2018, doi: 10.1158/1078-0432.CCR-17-0853.

[27] Q. Guo, C. Wang, D. Xiao, and Q. Huang, “A novel multi-label pest image classifier using the modified Swin Transformer and soft binary cross entropy loss,” Eng Appl Artif Intell, vol. 126, p. 107060, Nov. 2023, doi: 10.1016/j.engappai.2023.107060.

[28] L. Ferraro, G. Scala, L. Cerulo, E. Carosati, and M. Ceccarelli, “MOViDA: multiomics visible drug activity prediction with a biologically informed neural network model,” Bioinformatics, vol. 39, no. 7, Jul. 2023, doi: 10.1093/bioinformatics/btad432.

[29] J. V. Tu, “Advantages and disadvantages of using artificial neural networks versus logistic regression for predicting medical outcomes,” J Clin Epidemiol, vol. 49, no. 11, pp. 1225–1231, Nov. 1996, doi: 10.1016/S0895-4356(96)00002-9.

[30] W. G. Baxt, “Complexity, chaos and human physiology: the justification for non-linear neural computational analysis,” Cancer Lett, vol. 77, no. 2–3, pp. 85–93, Mar. 1994, doi: 10.1016/0304-3835(94)90090-6.

[31] H. Chen et al., “CytoBrain: Cervical Cancer Screening System Based on Deep Learning Technology,” J Comput Sci Technol, vol. 36, no. 2, pp. 347–360, Apr. 2021, doi: 10.1007/s11390-021-0849-3.

[32] Y. Xiao, J. Wu, Z. Lin, and X. Zhao, “A deep learning-based multi-model ensemble method for cancer prediction,” Comput Methods Programs Biomed, vol. 153, pp. 1–9, Jan. 2018, doi: 10.1016/j.cmpb.2017.09.005.

[33] W. G. Baxt, “Complexity, chaos and human physiology: the justification for non-linear neural computational analysis,” Cancer Lett, vol. 77, no. 2–3, pp. 85–93, Mar. 1994, doi: 10.1016/0304-3835(94)90090-6.

[34] Y. Zhang, L. Cao, D. Nguyen, and H. Lu, “TP53 mutations in epithelial ovarian cancer.,” Transl Cancer Res, vol. 5, no. 6, pp. 650–663, Dec. 2016, doi: 10.21037/tcr.2016.08.40.

[35] T. S. Ghezelayagh et al., “TP53 somatic evolution in cervical liquid-based cytology and blood from individuals with and without ovarian cancer and BRCA1 or BRCA2 germline mutations,” Oncogene, vol. 43, no. 31, pp. 2421–2430, Jul. 2024, doi: 10.1038/s41388-024-03089-y.

[36] R. Duchnowska et al., “Pathway-level mutation analysis in primary high-grade serous ovarian cancer and matched brain metastases.,” Sci Rep, vol. 12, no. 1, p. 20537, Nov. 2022, doi: 10.1038/s41598-022-23788-4.

[37] H. M. Sowter and A. Ashworth, “BRCA1 and BRCA2 as ovarian cancer susceptibility genes,” Carcinogenesis, vol. 26, no. 10, pp. 1651–1656, Oct. 2005, doi: 10.1093/carcin/bgi136.

[38] J. P. Geisler, “Frequency of BRCA1 Dysfunction in Ovarian Cancer,” CancerSpectrum Knowledge Environment, vol. 94, no. 1, pp. 61–67, Jan. 2002, doi: 10.1093/jnci/94.1.61.

[39] J. J. Krais and N. Johnson, “BRCA1 Mutations in Cancer: Coordinating Deficiencies in Homologous Recombination with Tumorigenesis,” Cancer Res, vol. 80, no. 21, pp. 4601–4609, Nov. 2020, doi: 10.1158/0008-5472.CAN-20-1830.

[40] C. Morrison, “The controlling role of ATM in homologous recombinational repair of DNA damage,” EMBO J, vol. 19, no. 3, pp. 463–471, Feb. 2000, doi: 10.1093/emboj/19.3.463.

[41] M. A. Serrano et al., “DNA-PK, ATM and ATR collaboratively regulate p53–RPA interaction to facilitate homologous recombination DNA repair,” Oncogene, vol. 32, no. 19, pp. 2452–2462, May 2013, doi: 10.1038/onc.2012.257.

[42] M. Krajewska et al., “ATR inhibition preferentially targets homologous recombination-deficient tumor cells,” Oncogene, vol. 34, no. 26, pp. 3474–3481, Jun. 2015, doi: 10.1038/onc.2014.276.

[43] K. Goswami, K. Venkatachalam, S. P. Singh, C. V. Rao, and V. Madka, “Chromatin Remodulator CHD4: A Potential Target for Cancer Interception,” Genes (Basel), vol. 16, no. 2, p. 225, Feb. 2025, doi: 10.3390/genes16020225.

[44] W. A. Schulz, A. Lang, J. Koch, and A. Greife, “The histone demethylase UTX/KDM6A in cancer: Progress and puzzles,” Int J Cancer, vol. 145, no. 3, pp. 614– 620, Aug. 2019, doi: 10.1002/ijc.32116.

[45] D. A. Solomon et al., “Mutational Inactivation of *STAG2* Causes Aneuploidy in Human Cancer,” Science (1979), vol. 333, no. 6045, pp. 1039–1043, Aug. 2011, doi: 10.1126/science.1203619.

[46] M. Carbone, H. Yang, H. I. Pass, T. Krausz, J. R. Testa, and G. Gaudino, “BAP1 and cancer,” Nat Rev Cancer, vol. 13, no. 3, pp. 153–159, Mar. 2013, doi: 10.1038/nrc3459.

[47] T. Takeda et al., “ARID1A gene mutation in ovarian and endometrial cancers (Review),” Oncol Rep, vol. 35, no. 2, pp. 607–613, Feb. 2016, doi: 10.3892/or.2015.4421.

[48] M. Saito et al., “Allelic imbalance and mutations of thePTEN gene in ovarian cancer,” Int J Cancer, vol. 85, no. 2, pp. 160–165, Jan. 2000, doi: 10.1002/(SICI)1097-0215(20000115)85:2<160::AID-IJC2>3.0.CO;2-5.

[49] S. Singer et al., “Nuclear Pore Component Nup98 Is a Potential Tumor Suppressor and Regulates Posttranscriptional Expression of Select p53 Target Genes,” Mol Cell, vol. 48, no. 5, pp. 799–810, Dec. 2012, doi: 10.1016/j.molcel.2012.09.020.

[50] S. Xu and M. A. Powers, “Nuclear pore proteins and cancer,” Semin Cell Dev Biol, vol. 20, no. 5, pp. 620–630, Jul. 2009, doi: 10.1016/j.semcdb.2009.03.003.

